# *Danio rerio* ST6GalNAc-IA is a versatile catalyst for mucin *O*-glycan sialylation

**DOI:** 10.64898/2026.12.21.775876

**Authors:** Nicole K. Thompson, Erika Eamer, Carmanah Hunter, Lisa M. Willis, Warren W. Wakarchuk

## Abstract

Chemoenzymatic approaches for bioactive glycoconjugate synthesis have helped overcome many of the obstacles presented by difficult carbohydrate linkages, but access to high-quality recombinant glycosyltransferases presents a significant financial burden to exploratory research. To address the biotechnological gap in synthesis of the cancer-associated sialyl-Tn antigen (STn) on authentic protein substrates, an orthologue of ST6GalNAc-I from *D. rerio* was cloned and expressed in *E. coli* as an MBP-fusion. Catalytic activity was confirmed to be metal-independent, with thermal sensitivity but broad pH compatibility and recognition of extended mucin-type *O*-glycan acceptor substrates. Assembly into an STn biosynthesis operon in *neu*^+^ *E. coli* enabled straightforward production of mucin-derived peptide substrates with STn as the major glycan across multiple glycosylation sites. A simple protein substrate carrying a single STn glycan was able to be extended with α-2,8-sialic acid using the *C. jejuni* Cst-II to generate a substrate for bacterial polysialyltransferases. Overall, the versatility of DrST6GalNAc-IA presents valuable opportunities for the selective modification of glycoproteins and peptides for the study of STn-dependent reactions and interactions.

**Graphical Abstract:** 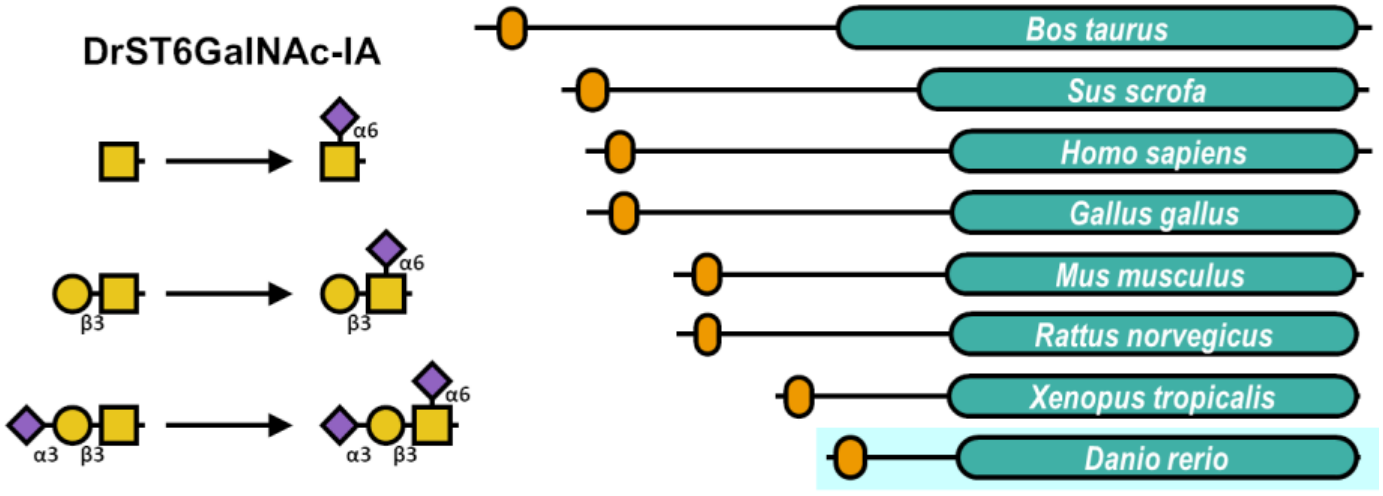

## 1. Introduction

The synthesis of bioactive glycans by conventional chemistry remains a difficult undertaking despite advances in synthetic methodology. In the past two decades, the combination of chemistry along with enzymatic approaches for the synthesis of difficult carbohydrate linkages has opened the field to permit the synthesis of authentic human glycans on a scale that make them available for biological experiments (1, 2). Glycosyltransferases represent an essential class of biocatalysts, allowing precise regio- and stereoselective attachment of natural and modified monosaccharides onto diverse acceptors including proteins, lipids, and small molecules. Advancements in recombinant glycosyltransferase production have profoundly impacted research efforts in chemoenzymatic synthesis of defined glycoconjugates such as mucin analogs (3), glycosphingolipids (4, 5), HMOs (6), and other key sialosides (7). Immobilized enzyme reactors utilizing glycosyltransferases have also been of interest for simplifying the process design of glycan humanization for recombinant glycoprotein therapeutics (8, 9). Together, such applications demonstrate the robust potential of these enzymes to not only improve modern biotechnological manufacturing capabilities, but also to facilitate fundamental research in both health- and disease-associated glycobiology.

Of particular interest in glycan synthesis and humanization are sialic acids, a family of nine carbon carboxylated monosaccharides which serve as key determinants of molecular and cellular recognition events due to their polarity, negative charge, and presence on the non-reducing end of the conjugate (10). An inherent microheterogeneity of the sialoglycome arises from the diversity of glycosidic linkages and degree of polymerization, with mono-, di-, oligo-, and polysialic acid playing distinct roles in physiological processes (11). As such, the enzymes that catalyze the formation of various terminal sialic acid linkages are some of the most used glycosyltransferases for *in vitro* syntheses (12). Cell surface modification via selective exo-enzymatic labelling has largely leveraged recombinant sialyltransferases by exploiting tolerances for derivatized sialic acid donor substrates (2). Mammalian sialyltransferases have been thoroughly investigated for their ability to transfer sialic acids modified at the C5 or C9 positions (13-15), while also possessing more stringent acceptor specificity than their bacterial counterparts (16).

Eukaryotic sialyltransferases, belonging to CAZy family GT-29 (17), are further grouped into subfamilies based on glycosidic linkage (11). The ST6GalNAc subfamily transfers sialic acid to the 6-position of *N*-acetylgalactosamine residues found in mucin type *O*-glycans. These enzymes have been less studied than those which make linkages to galactose residues (ST3Gal and ST6Gal), and ST6GalNAc-I has been difficult to obtain as a recombinant enzyme (18). Commercial availability is prohibitively expensive, being in the range of $40/µg at the time of writing this manuscript, which makes preparative synthetic work difficult to achieve. ST6GalNAc-I is responsible for the cancer-associated α2,6-sialyl-*N*-acetylgalactosamine structure known as the sialyl-Tn antigen (19, 20) (STn, GlyTouCan: G36123IU). While there are some bacterial enzymes from GT-80 that make this linkage, this has only been demonstrated on small molecule substrates, and a small synthetic peptide but not proteins (21, 22). In this paper we describe the expression and characterization of a *Danio rerio* ST6GalNAc-I orthologue in *Escherichia coli* and demonstrate its utility in making sialylated *O*-glycans on glycopeptide substrates *in vitro* and in *Escherichia coli*.

## 2. Results and Discussion

### 2.1 Expression and purification of DrST6GalNAc-I catalytic domain

Two isoforms of ST6GalNAc-I have previously been identified in *D. rerio* through spatial transcriptomics of adult zebrafish, of which DrST6GalNAc-IA is the major isozyme (23). Encoded by the *ST6GALNAC1*.*1* gene, DrST6GalNAc-IA diverges notably from mammalian orthologues in the size of its intrinsically disordered luminal stem region between the transmembrane helix and GT29 family catalytic domain (**Fig. 1**). While this stem region is poorly conserved at the primary sequence level, its unusual length is demonstrated across mammalian evolution. Secondary structure prediction and AlphaFold models indicate an extended stem region in hST6GalNAc-I of about 215 amino acids, comprising 36% of the total polypeptide chain, while the same region for DrST6GalNAc-IA is only about 40 amino acids. The catalytic domain, including the active site architecture, remains highly conserved, suggesting that DrST6GalNAc-IA should accept similar acceptor substrates.

**Fig. 1.**
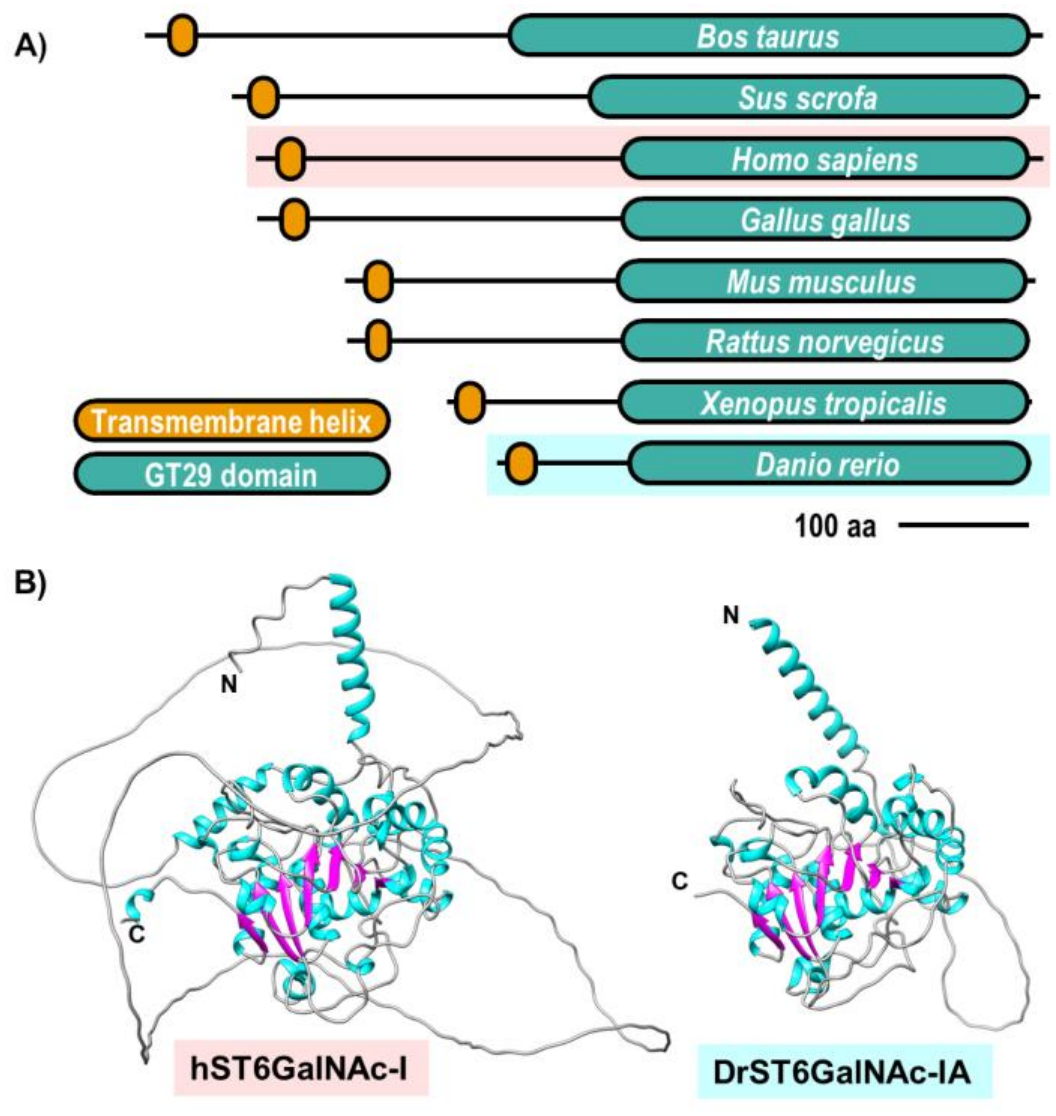
Structural diversity of ST6GalNAc-I orthologues. **A)** Transmembrane and catalytic domain architecture across vertebrates. **B)** AlphaFold predicted structures of human and *D. rerio* ST6GalNAc-I.

Larger scale expression of hST6GalNAc-I in mammalian tissue culture has been reported but was hampered by proteolysis of the secreted protein (24). There has also been a report of hST6GalNAc-I being isolated from an *E. coli* expression system, but the expression level was too low for practical synthesis purposes requiring a Western blot for detection (25).

Bacterial expression of the DrST6GalNAc-IA catalytic domain was facilitated by fusion with the *E. coli* maltose binding protein (MBP) as an N-terminal tag. Truncation of the transmembrane domain enabled high levels of protein production as an MBP-fusion in *E. coli* (**Fig. S1**). While much of the total enzyme was insoluble, purification from the soluble supernatant still yielded 50-60 mg/L over three biological replicates. Expression of the human orthologue produced slightly higher amounts of soluble protein, but there was a complete lack of activity from both the crude lysates and purified material (data not shown).

### 2.2 Acceptor substrate specificity

The acceptor specificity of the human orthologue was previously characterized (19, 20), where Tn containing glycopeptides/glycoproteins were shown to be the best substrates. DrST6GalNAc-IA has activity much like the human counterpart in that it prefers the Tn antigen (GalNAcα-Ser/Thr; GlyTouCan: G57321FI) as a substrate, but only on a peptide. As in previous work, we saw no activity on simple GalNAc-α substrates (data not shown), and so a peptide-based substrate was designed for our characterization of DrST6GalNAc-IA. To produce various glycoforms of a simple *O*-glycopeptide substrate, the Streptococcal Protein G B1 domain (GB1, commonly used as an expression- and solubility-enhancing tag for small fusion proteins (26-28)) was expressed with an N-terminal His_6_-tag for purification and C-terminal sequon peptide (T2seq) of sequence PGP**T**PAP **(Fig. 2A**). This peptide sequence was selected based on Isoform Specific O-Glycosylation Prediction (ISOGlyP) scores for favourable recognition by the human polypeptide *N*-acetylgalactosaminyl transferase isoform 2 (hGalNAc-T2) (29). The GB1-T2seq fusion peptide was co-expressed with a Tn antigen biosynthesis operon (Tn-OGO) in *E. coli* as described previously (30). In brief, the Tn-OGO carried on a second plasmid contains the human GALNT2 gene for transfer of the initial GalNAc residue, along with accessory genes for transferase folding and epimerization of UDP-GlcNAc to UDP-GalNAc. Further extension to Core 1 (Galβ1-3GalNAcα; GlyTouCan: G00031MO) or 3-sialyl-Core 1 (Neu5Acα2-3Galβ1-3GalNAcα; GlyTouCan: G65562ZE) glycans was performed enzymatically in order to ensure glycan homogeneity. We observed that DrST6GalNAc-IA could convert Tn, Core 1 and 3-sialyl-Core 1 to the corresponding 6-sialyl product **(Fig. 2B**), which mirrors activity seen with the human orthologue (20).

**Fig. 2.**
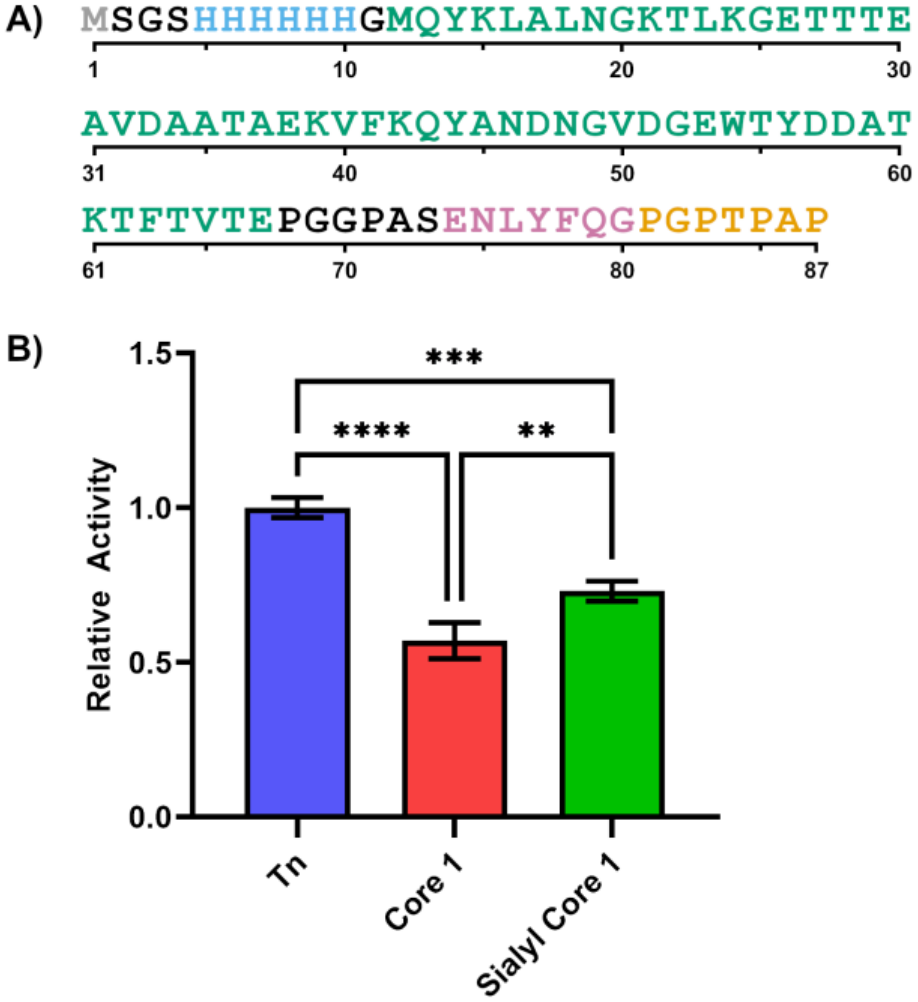
Acceptor substrate design and sialylation by DrST6GalNAc-IA. **A)** Amino acid sequence of GB1-T2seq peptide. The His_6_-tag is shown in blue, the GB1 domain in green, the TEV site in pink, and the glycosylation sequon in orange. Predicted site of glycosylation is Thr84. **B)** Relative activity of DrST6GalNAc-IA with acceptor substrate glycoforms, calculated as initial rate normalized to Tn control. Error bars represent standard deviation of three independent experiments. Statistical analysis was performed by one-way ANOVA with Tukey’s multiple comparisons test.

### 2.3 Temperature, pH, and cofactor profiles of STn synthase activity

To improve the utility of DrST6GalNAc-IA for large scale synthesis applications, we next sought to optimize the assay conditions for STn synthesis specifically. Preliminary activity assays on crude lysate hinted that DrST6GalNAc-IA has considerable instability at temperatures above 20 °C with STn synthase activity that was not sustained beyond two hours at 30 °C. Thus, strict temperature control was required during purification. This is perhaps not surprising as *D. rerio* normally lives at temperatures below 30 °C (31). We formally assessed the effect of temperature (**Fig. 3A**), divalent metal cofactors (**Fig. 3B**), and a pH, choosing a range of 5.0–8.0 to cover physiological pH ranges of interest for both Golgi lumenal and bacterial cytoplasmic conditions (**Fig. 3C**) on stability of the purified enzyme. The pH optimum was observed to be 6.0, though it is possible that buffer effects had some influence here as the enzyme activity was uniformly better in all Na-MES reactions (5.5-6.5) compared to those containing Na-HEPES (7.0-8.0).

**Fig. 3.**
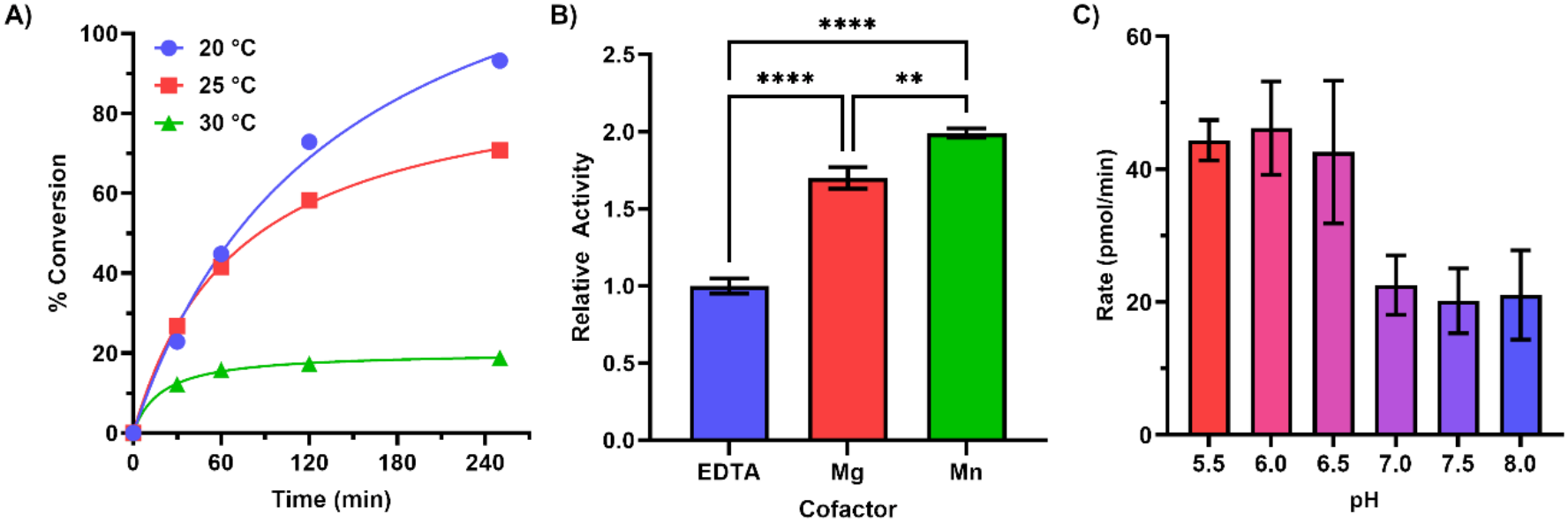
Characterization of DrST6GalNAc-IA catalytic conditions. **A)** Effect of temperature on STn synthesis. **B)** Relative activity of DrST6GalNAc-IA with Mg^2+^ or Mn^2+^ cofactors, normalized to EDTA control. **C)** Effect of pH on rate of STn synthesis. Error bars represent standard deviation of three independent experiments. Statistical analysis was performed by one-way ANOVA with Tukey’s multiple comparisons test.

While the low temperature optimum is unusual, the enhancement from Mn^2+^ and a slightly acidic pH are typical for eukaryotic sialyltransferases (32).

### 2.4 Donor substrate kinetics

To better understand the application of DrST6GalNAc-IA in the context of humanized glycoconjugates, we sought to calculate kinetic parameters for the donor substrate CMP-Neu5Ac. This was determined by monitoring the conversion of Tn-GB1-T2seq to STn-GB1-T2seq at varying CMP-Neu5Ac concentrations. We were pleased to observe that, while the reaction rate was slow *in vitro*, the enzyme catalyzed the complete conversion of substrate to product at a variety of CMP-Neu5Ac concentrations, making it extremely useful as a synthetic tool. We measured an apparent K_m_ of 7.7 mM based on stopped glycopeptide assays (**Fig. 4**). As this was not from a continuous assay, the calculated Km is for us only a guideline for our application toward synthesis.

**Fig. 4.**
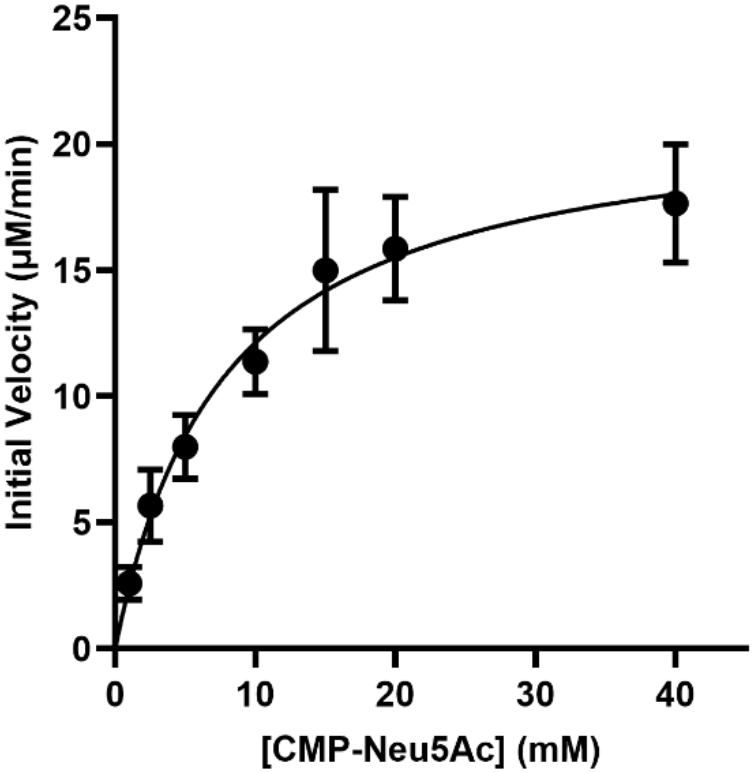
Michaelis-Menten kinetics of ST6GalNAc-IA with CMP-Neu5Ac and the Tn-GB1-T2seq peptide substrate. Error bars represent standard error of the mean for three biological replicates.

It is not clear why the apparent Km is substantially higher than reported values for the human orthologue of this enzyme (108 µM for cell culture expressed (20). The previous assays in the literature were performed with radio-labelled CMP-Neu5Ac and the acceptor glycoprotein asialofetuin, which accounts for some of the discrepancy. Since the human orthologue reported widely varied activity on different mucin derived glycopeptides, more precise kinetic measurements would need to be performed on a variety of individual glycopeptides and glycoprotein substrates, depending on the synthetic target. It should also be noted that many of the tissues in which DrST6GalNAc-IA is most abundantly expressed have also been shown to have predominantly Kdn (for skin, liver, and intestines) or Neu5Gc (for ovary) as the major sialic acid found on *O*-glycans (23), so it is reasonable that the major donor substrate used in nature may not be CMP-Neu5Ac.

### 2.5 De novo biosynthesis of STn mucin peptides in E. coli

We have previously made various *O*-glycan operons (OGOs) to produce sialylated glycoproteins in an engineered strain of *E. coli* that makes CMP-Neu5Ac (33). To determine if we could further engineer this strain to make truncated STn glycans on proteins, we added the gene for DrST6GalNAc-IA downstream of our existing Tn-OGO (**Fig. 5A**). Three protein constructs based on the GB1 fusion described above in Section 2.2 were then tested with this STn-OGO, differing only in their C-terminal peptide sequence for glycosylation. The synthetic T2seq peptide, a peptide from the MUC1 N-terminal repeat sequence (MUC1N), as well as a MUC5AC derived peptide were compared. These fusion peptides were isolated and analyzed by HPLC and intact LC-MS. The proportion of glycosylation is shown in the HPLC traces in **Fig. 5B**. As the two mucin-derived peptides each contained multiple glycosylation sites, heterogeneity was further examined through intact MS analysis shown in **Fig. 6**. Most of the glycosylated molecules from the MUC5AC did carry a sialic acid, which suggests the DrST6GalNAc-IA is not the limiting enzyme for glycosylation in these cells.

**Fig. 5.**
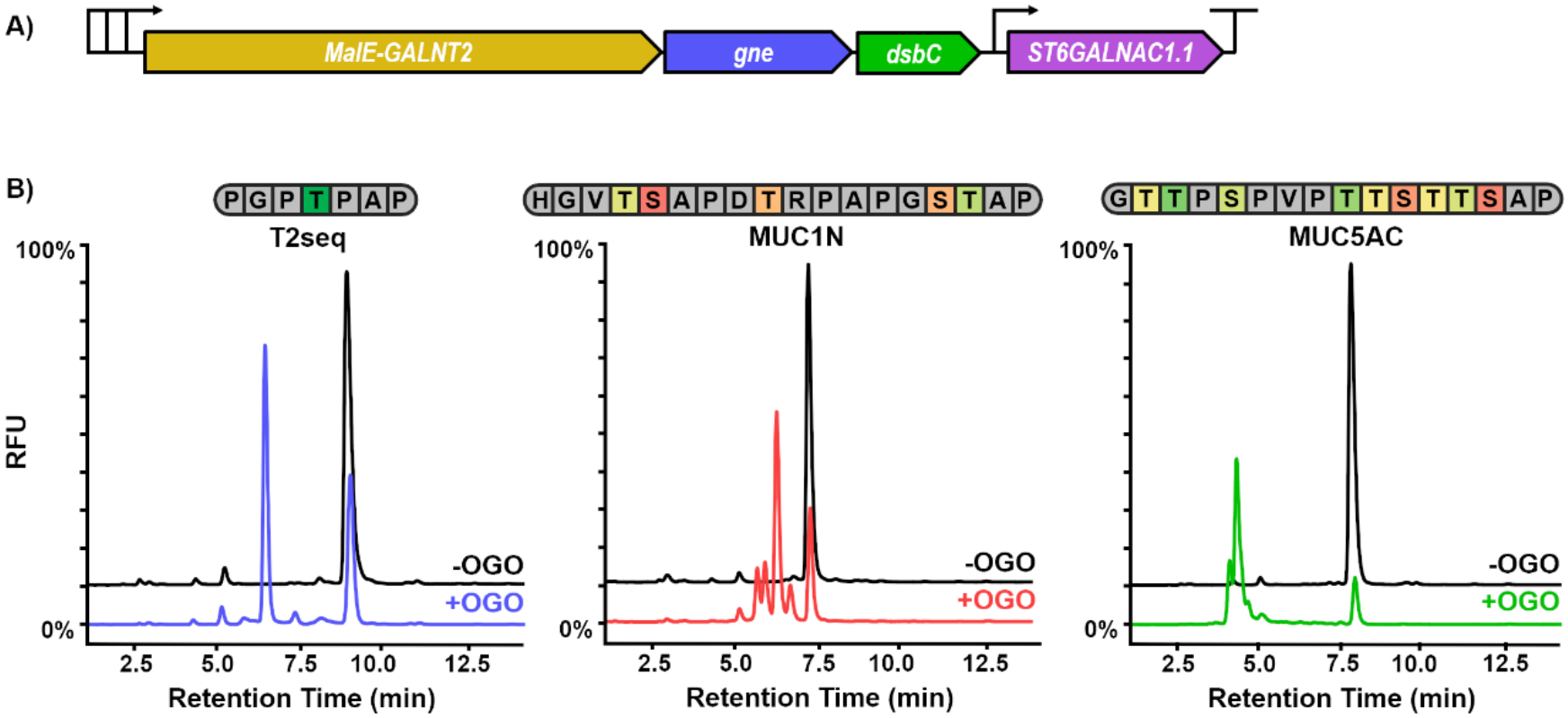
STn-OGO and acceptor peptide co-expression. **A)** Diagram of gene arrangement in STn-OGO, with a triple promoter (3x Ptac) region at the start of the full expression cassette and a single Ptac upstream of the ST6GALNAC1.1 gene. **B)** RP-HPLC of GB1-peptide substrates co-expressed with and without the STn-OGO. C-terminal peptide sequences are shaded based on ISOGlyP score for propensity of glycosylation by hGalNAc-T2 (green = favourable, red = unfavourable).

**Fig. 6.**
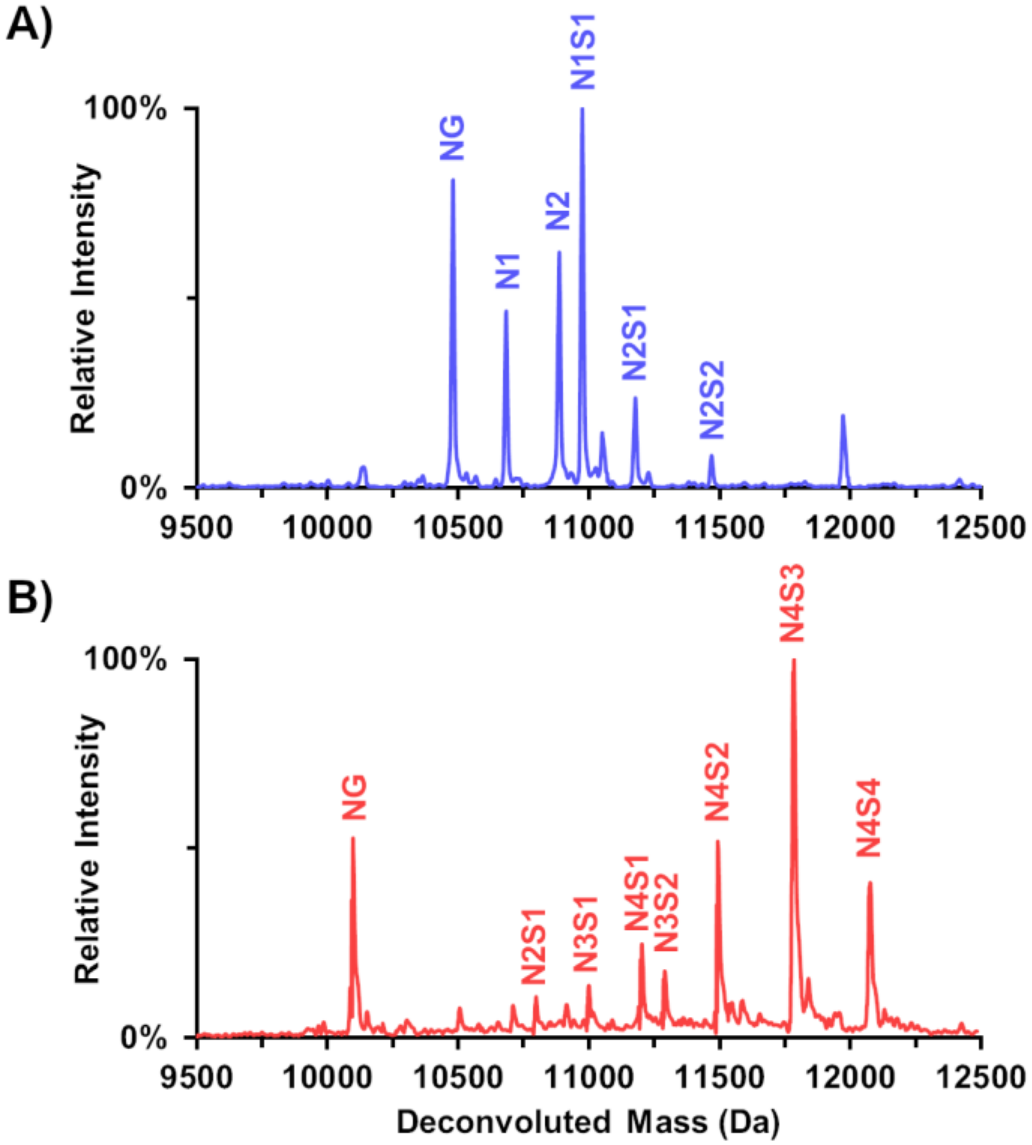
Intact mass analysis of STn glycopeptides **A)** GB1-MUC1N, and **B)** GB1-MUC5AC. Peaks are labelled according to the number of monosaccharide residues (NG = non-glycosylated, N = HexNAc, S = sialic acid).

All three peptides were modified to varying extents. While there is still some unmodified protein in these preparations, the total glycosylated species on average (from three biological replicates) amounted to 75% for GB1-T2seq with one glycosylation site, 89% for GB1-MUC1N with up to 2 sites (one major and one minor), and 94% for GB1-MUC5AC with four sites.

### 2.6 Enzymatic synthesis of minimal α-2,8-sialosides for polysialylation

The STn antigen offers a remarkably simplified route by which to enzymatically synthesize a simple sialylated glycan. In the interest of studying bacterial polysialyltransferases, another useful class of recombinant sialyltransferases, we sought to develop a facile method for synthesis of α-2,8-sialylated *O*-glycans by adapting a two-step *in vitro* enzymatic approach (34). This approach leveraged the ability of a bacterial polysialyltransferase (bPST) from *Neisseria meningitidis* to broadly recognize sialosides wherein the acceptor glycan is primed with at least one terminal α-2,8-sialic acid. While the established literature used the *Campylobacter jejuni* Cst-II α-2,8-sialyltransferase to prime *N*-glycans containing α-2,6-linked sialic acid for this purpose, we hypothesized that Cst-II could also be used to prime the STn antigen, producing a diSTn structure (Neu5Acα2-8Neu5Acα2-6GalNAcα; GlyTouCan: G25604VV). **Fig. 7** shows the sequential enzymatic modification of Tn-GB1-T2seq to achieve precisely that, with a visible molecular weight shift upon each sialic acid addition. The diSTn structure was recognized by bPST and appears to be completely consumed in the reaction. Interestingly, the polysialylated GB1-T2seq is seen mostly within a narrow molecular weight range, suggesting some degree of uniformity to the length of polysialic acid.

**Fig. 7.**
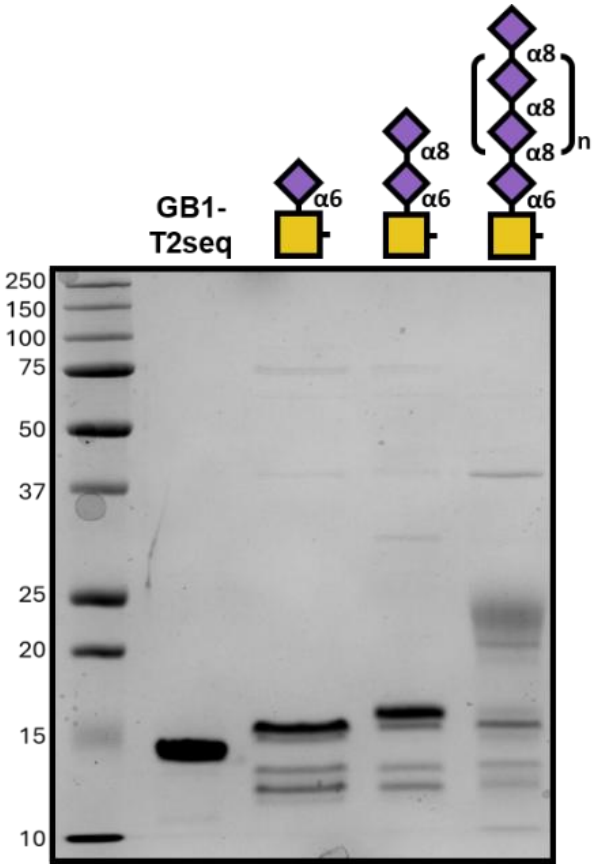
Polysialylation of GB1-T2seq via α-2,8 priming of STn antigen with Cst-II. The icons represent the product glycan on the T2seq peptide.

### 2.7 Transfer of modified sialic acids

We investigated the ability of DrST6GalNAc-IA to transfer fluorescently labelled sialic acids. The synthesis of these modified sialic acids was previously described (15). For the previous study we used native proteins that carried either *N*- or *O*-linked glycans. A convenient protein for examining the synthesis of *O*-linked glycans was the human interferon-α2b (hIFN-α2b) with a single GalNAc at its native position (35).

DrST6GalNAc-IA was able to transfer both modified sialic acids, though the C5 derivatized version was transferred more efficiently. This provides a method to identify α-GalNAc residues on proteins either with or without the Core 1 galactose residue.

**Fig. 7.**
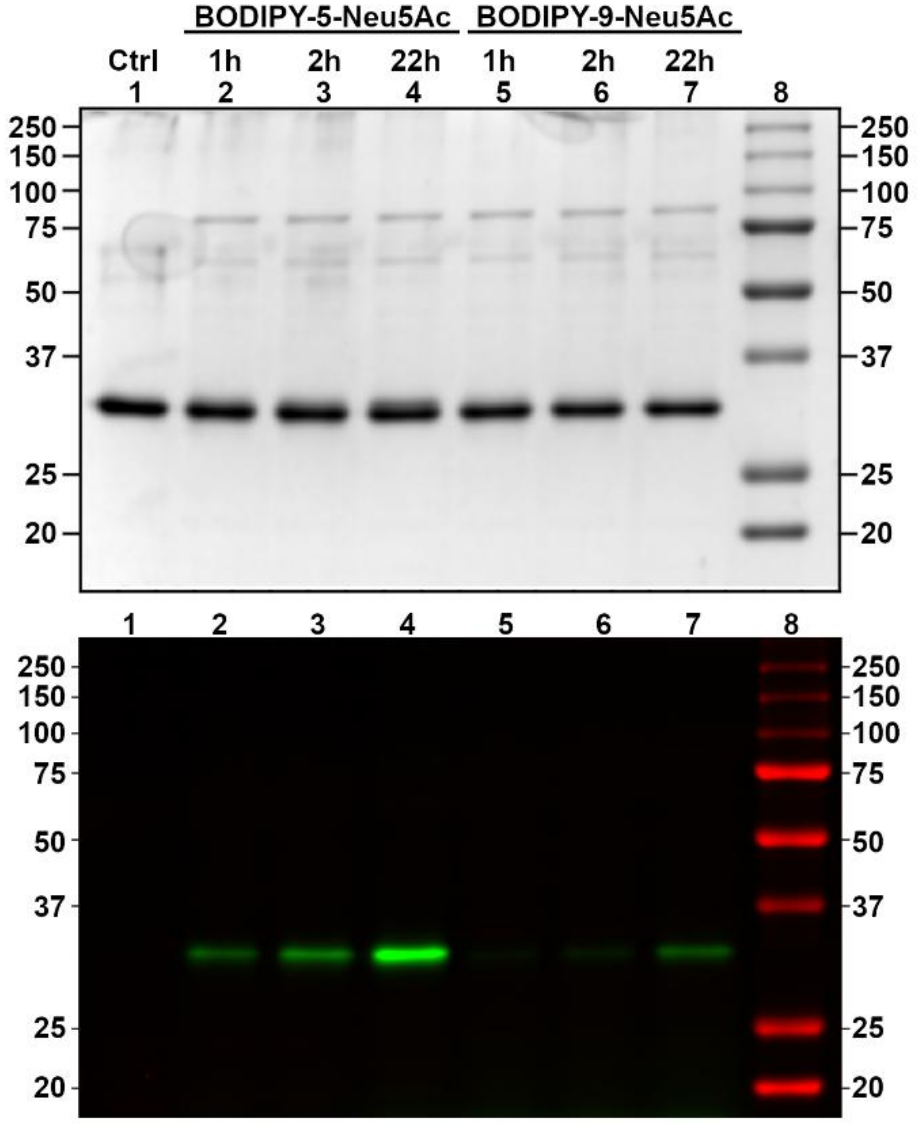
Transfer of BODIPY-FL-5-Neu5Ac and BODIPY-FL-9-Neu5Ac to IFN-α2b with a single Tn glycan. The top panel shows the Coomassie blue stained SDS-PAGE gel of the enzyme reaction samples, whereas the lower panel show a fluorescent image of the same SDS-PAGE gel. The image was taken using blue LED epi-illumination with emission filter 532/28 nm.

## 4. Conclusion

Having a toolbox of enzymes for glycan synthesis ensures that making tailored molecules for various experiments is simplified. Although there remain many contexts where a particular glycan linkage is still problematic for larger scale synthesis, the enzyme we describe here to make the STn glycan addresses the difficulty many have had in producing the human enzyme. DrST6GalNAc-IA production in *E. coli* instead of mammalian cell culture broadens the accessibility of this important catalyst for applications in glycoengineering, with the ability to obtain high yields of biologically active enzyme from a fast growing and adaptable host ultimately facilitating the further investigation of STn-mediated interactions across disease-associated cellular states.

## 5. Materials and Methods

### 5.1 Bacterial strains

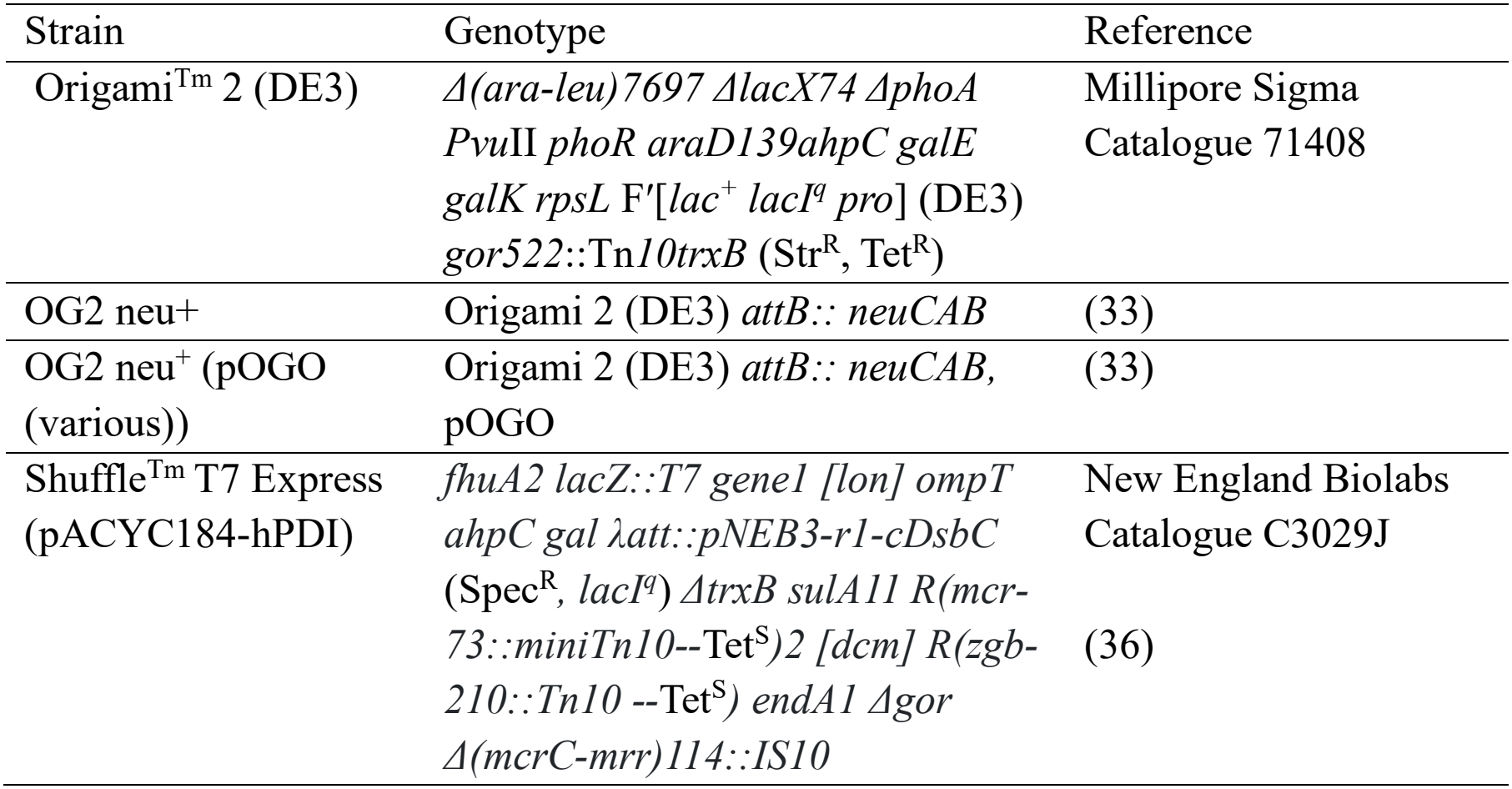

### 5.2 Molecular cloning and expression

A codon-optimized DNA sequence encoding the catalytic domain of DrST6GalNAc-IA (UniProt: A0A8M9QEC7; amino acids 28-406) was obtained from Integrated DNA Technologies and cloned into a modified pCWori+ vector downstream of an MBP tag (15) with a short linker (PTPTP**<u>ENLYFQG</u>)** in between the MBP and enzyme which contains a TEV protease cleavage site. Shake flask cultures of *E. coli* SHuffle T7 Express (New England Biolabs) co-transformed with a previously described chaperone plasmid pACYC184-hPDI (37) were grown at 30 °C, 180 rpm, in 250 mL 2xYT medium supplemented with 0.2% glucose, 150 µg/mL ampicillin, and 25 µg/mL chloramphenicol. Expression was induced with 0.5 mM IPTG at OD_600_ 0.4-0.6, with overnight incubation at 20 °C.

### 5.3 MBP-DrST6GalNAc-IA purification

Cell pellets were resuspended in amylose column binding buffer (20 mM Tris-HCl, 200 mM NaCl, pH 7.4) with the addition of 10 μg/mL Dnase I (Millipore Sigma) and 1X SIGMAFAST Protease Inhibitor Cocktail (Millipore Sigma), then lysed using a Emulsiflex C3 High Pressure Homogenizer (Avestin Inc.). Lysates were centrifuged at 18,000 RCF for 30 mins at 4 °C, filtered with 0.2 μm PES, and purified on a 5 mL MBPTrap column (Cytiva) following manufacturer recommendations.

### 5.4 Enzyme assays

The GB1-T2seq peptide substrate was prepared via co-expression with a Tn antigen biosynthesis operon in *E. coli* Origami 2(DE3) as described previously (30). Further extension to Core 1 or 3-sialyl-Core 1 glycans was performed enzymatically using recombinant *Drosophila* C1GalT and porcine ST3Gal-I as reported previously (38, 39).

For assessment of acceptor substrate specificity, the purified DrST6GalNAc-IA was assayed at 20 °C in 20 μL reactions containing 50 mM Na-HEPES pH 8.0, 0.5 mg/mL enzyme, 1 mM CMP-Neu5Ac, 10 mM MgCl_2_, and 1 mg/mL GB1-T2seq of the various specified glycoforms.

Assay optimization was in 20 μL reactions containing 0.5 mg/mL enzyme, 1 mM CMP-Neu5Ac, 1 mg/mL Tn-GB1-T2seq, 10 mM metal cofactor (or EDTA), and either 50 mM Na-MES (pH 5.5-6.5) or 50 mM Na-HEPES (pH 7.0-8.0). Temperature comparisons were performed in 50 mM Na-HEPES pH 8.0 with no cofactor, pH comparisons were performed at 20 °C with no cofactor, and cofactor comparisons were performed at 20 °C in 50 mM Na-HEPES pH 8.0. Reactions were monitored by RP-HPLC using a BioResolve RP mAb polyphenyl column (3.0 × 100 mm, 2.7 μm, 450Å; Waters Corporation). A Shimadzu Prominence Series HPLC was used with fluorometric detection (Shimadzu RF-2030; ex 280/em 335) and a 10 min elution gradient of 24–26% ACN in 0.1% trifluoroacetic acid, at a flow rate of 1 mL/min and a temperature of 60 °C.

### 5.5 Donor kinetics

Assays for donor kinetics calculations were conducted at 20 °C in a 50 μL reaction volume containing 50 mM Na-MES pH 6.5, 3 mg/mL GB1-Tn, 0.2 mg/mL DrST6GalNAc-IA, and 1–40 mM CMP-Neu5Ac. Reactions were quenched at timed intervals by the addition of an equal volume of acetonitrile. Kinetic parameters were determined using non-linear regression in GraphPad Prism version 11.1.

### 5.6 STn biosynthesis operon cloning and co-expression with mucin peptides

The DrST6GalNAc-1A coding sequence was assembled into a minimal operon for mucin-type *O*-glycan biosynthesis downstream from *GALNT2, gne*, and *dsbC* coding sequences in a pACYC184 derived backbone. This STn *O*-glycosylation operon (STn-OGO) plasmid was transformed into *E. coli* OG2-*neu*^+^(33) along with a second plasmid (pET21b-GB1) for acceptor substrate expression. The acceptor substrate in all cases was GB1 with varying C-terminal peptides for *O*-glycosylation, either the synthetic T2seq peptide (PGPTPAP), a MUC1N peptide (PAHGVTSAPDTRPAPGSTAP), or a MUC5AC peptide (GTTPSPVPTTSTTSAP). Growth and induction conditions for co-expression of these two plasmids was as described for DrST6GalNAc-IA production (Section 3.2), but the soluble supernatant after centrifugation was instead purified by IMAC on a 5 mL Roche cOmplete His-tag purification column (Millipore Sigma) following manufacturer recommendations.

For quantitative glycoform resolution, the STn-GB1 peptides were analyzed by RP-HPLC using a BioResolve RP mAb polyphenyl column (3.0 × 100 mm, 2.7 μm, 450Å; Waters Corporation). A Shimadzu Prominence Series HPLC was used with fluorometric detection (Shimadzu RF-2030; ex 280/em 335) and a 15 min elution gradient of 24–27% ACN in 0.1% trifluoroacetic acid, at a flow rate of 1 mL/min and a temperature of 60 °C.

For molecular weight determination, LC-MS was performed using a Phenomenex Aeris WIDEPORE XB-C8 column (2.1 x 50 mm, 3.6 µm, 200Å). An Agilent 1200 SL HPLC System was used with a flow rate of 0.45 mL/min and a temperature of 40 °C. Samples were injected under equilibrated conditions of 95% mobile phase A (0.1% formic acid in water) and 5% mobile phase B (0.1% formic acid in ACN). Elution of the analytes followed a linear gradient from 5% to 10% mobile phase B for 1 minute, 10% to 65% mobile phase B over 6.5 minutes, 65% to 98% mobile phase B over 0.5 minutes, kept at 98% mobile phase B for 1 minute, then back to 5% mobile phase B over 1 minute. Mass spectra were acquired in positive mode of ionization using an Agilent 6220 Accurate-Mass TOF HPLC/MS system equipped with a dual sprayer electrospray ionization source with the second sprayer providing a reference mass solution. Data analysis was performed using the UniDec software package version 8.2.1.

### 5.7 Transfer of modified sialic acids

BODIPY-FL-5-Neu5Ac-CMP and BODIPY-FL-9-Neu5Ac-CMP were prepared as described previously (15). Reactions were incubated at 20 °C in 10 µL total volumes containing 50 mM Na-MES pH 6.5, 0.5 mg/mL DrST6GalNAc-IA, 0.2 mM BODIPY-FL-5- or BODIPY-FL-9-Neu5Ac-CMP, 10 mM MgCl_2_, and 2 mg/mL hIFN-α2b. Reactions were stopped by dilution with 1X Laemmli loading buffer, then analyzed by SDS-PAGE. Fluorescence imaging was performed prior to Coomassie staining, using a ChemiDoc MP Imaging System (Bio-Rad).

### 5.8 Synthesis and polysialylation of disialyl-Tn antigen

To generate a primed α-2,8-sialyl substrate for polysialylation, Tn-GB1-T2seq produced as described in section 3.4 was incubated at 3 mg/mL in 0.1 M Na-HEPES pH 7.4 with 10 mM MnCl_2_, 5 mM CMP-Neu5Ac, and 0.2 mg/mL DrST6GalNAc-IA at 20 °C for 18 hrs. The crude STn reaction mixture was then converted to diSTn through the addition of 0.1 mg/mL Cst-II, 0.05 U/mL alkaline phosphatase, and fresh CMP-Neu5Ac to 1 mM. After incubation at 37 °C for 90 minutes the reaction was diluted 4-fold with 25 mM Na-HEPES pH 8 and purified on a DEAE-FF anion exchange column (Cytiva 17515401). The column was washed with 25 mM Na-HEPES pH 8 and product was eluted in a gradient of 0 – 2 M NaCl in wash buffer over 15 column volumes. Product fractions were concentrated and 25 mM Na-HEPES pH 8 was added to dilute the final concentration of NaCl to approximately 0.2 M.

Polysialylation was performed using an enhanced mutant of bPST (40). The purified diSTn-GB1-T2seq was incubated at 5.5 mg/mL in 0.1 M Tris pH 8 with 10 mM MgCl_2_, 10 mM CMP-Neu5Ac, and 0.05 mg/mL bPST at 37 °C for 1 hour. The reaction mixture was diluted 3-fold with H_2_O, and bPST was removed by passing the reaction mixture through a HiTrap Heparin column (Cytiva 17040601). Product fractions were diluted in 0.1 M Tris pH 8 and concentrated using a 3 kDa MWCO centrifugal filter unit (Millipore UFC900308).

### 5.9 Statistical Analysis

Statistical analyses, kinetics calculations, and graph preparation were performed using GraphPad Prism version 11.1.

## References

1. Ma S, Gao J, Tian Y, Wen L. Recent progress in chemoenzymatic synthesis of human glycans. Organic & Biomolecular Chemistry. 2024;22(38):7767–85.

2. Woolcott SN, Da Barp I, Capicciotti CJ, Cui H, Edgar LJ. Sialoglycan engineering empowered by recombinant sialyltransferases. Biochimica et Biophysica Acta (BBA) - General Subjects. 2026;1870(6):130927.

3. Wood AM, Wardzala CL, Kramer JR. Chemoenzymatic synthesis of sialylated and fucosylated mucin analogs reveals glycan-dependent effects on protein conformation and degradation. RSC Chemical Biology. 2025;6(8):1336–52.

4. Bai Y, Yu H, Chen X. Chemoenzymatic Synthesis and Facile Purification of Gangliosides. Curr Protoc. 2021;1(3):e91.

5. Chiang YC, Wu CY, Chiang PY, Adak AK, Lin CC. A concise chemoenzymatic total synthesis of neutral Globo-series glycosphingolipids Globo A and Globo B, and Forssman and para-Forssman antigens. Glycoconj J. 2023;40(5):551–63.

6. Zheng J, Xu H, Fang J, Zhang X. Enzymatic and chemoenzymatic synthesis of human milk oligosaccharides and derivatives. Carbohydr Polym. 2022;291:119564.

7. Schelch S, Zhong C, Petschacher B, Nidetzky B. Bacterial sialyltransferases and their use in biocatalytic cascades for sialo-oligosaccharide production. Biotechnol Adv. 2020;44:107613.

8. Makrydaki E, Donini R, Krueger A, Royle K, Moya Ramirez I, Kuntz DA, et al. Immobilized enzyme cascade for targeted glycosylation. Nat Chem Biol. 2024;20(6):732–41.

9. DeBono NJ, Cain J, Lin C-H, Packer NH, Moh ESX. Immobilised enzyme reactors for post-production glycan modification of purified glycoproteins. Frontiers in Molecular Biosciences. 2026;Volume 13 – 2026.

10. Angata T, Varki A. Chemical diversity in the sialic acids and related alpha-keto acids: an evolutionary perspective. Chem Rev. 2002;102(2):439–69.

11. Harduin-Lepers A. The vertebrate sialylation machinery: structure-function and molecular evolution of GT-29 sialyltransferases. Glycoconj J. 2023;40(4):473–92.

12. Chen X. Enabling Chemoenzymatic Strategies and Enzymes for Synthesizing Sialyl Glycans and Sialyl Glycoconjugates. Accounts of Chemical Research. 2024;57(2):234–46.

13. Groß HJ, Brossmer R. Enzymatic transfer of sialic acids modified at C-5 employing four different sialyltransferases. Glycoconjugate Journal. 1995;12(6):739–46.

14. Gross HJ, Rose U, Krause JM, Paulson JC, Schmid K, Feeney RE, et al. Transfer of synthetic sialic acid analogues to N- and O-linked glycoprotein glycans using four different mammalian sialyltransferases. Biochemistry. 1989;28(18):7386–92.

15. Abukar T, Rahmani S, Thompson NK, Antonescu CN, Wakarchuk WW. Development of BODIPY labelled sialic acids as sialyltransferase substrates for direct detection of terminal galactose on N- and O-linked glycans. Carbohydr Res. 2021;500:108249.

16. Rao FV, Rich JR, Rakic B, Buddai S, Schwartz MF, Johnson K, et al. Structural insight into mammalian sialyltransferases. Nature structural & molecular biology. 2009;16(11):1186–8.

17. Drula E, Garron M-L, Dogan S, Lombard V, Henrissat B, Terrapon N. The carbohydrate-active enzyme database: functions and literature. Nucleic Acids Research. 2022;50(D1):D571–D7.

18. Moremen KW, Ramiah A, Stuart M, Steel J, Meng L, Forouhar F, et al. Expression system for structural and functional studies of human glycosylation enzymes. Nature Chemical Biology. 2018;14(2):156–62.

19. Ikehara Y, Kojima N, Kurosawa N, Kudo T, Kono M, Nishihara S, et al. Cloning and expression of a human gene encoding an N-acetylgalactosamine-alpha2,6-sialyltransferase (ST6GalNAc I): a candidate for synthesis of cancer-associated sialyl-Tn antigens. Glycobiology. 1999;9(11):1213–24.

20. Marcos NT, Pinho S, Grandela C, Cruz A, Samyn-Petit B, Harduin-Lepers A, et al. Role of the human ST6GalNAc-I and ST6GalNAc-II in the synthesis of the cancer-associated sialyl-Tn antigen. Cancer research. 2004;64(19):7050–7.

21. Ding L, Zhao C, Qu J, Li Y, Sugiarto G, Yu H, et al. A Photobacterium sp. α2-6-sialyltransferase (Psp2,6ST) mutant with an increased expression level and improved activities in sialylating Tn antigens. Carbohydr Res. 2015;408:127–33.

22. Malekan H, Fung G, Thon V, Khedri Z, Yu H, Qu J, et al. One-pot multi-enzyme (OPME) chemoenzymatic synthesis of sialyl-Tn-MUC1 and sialyl-T-MUC1 glycopeptides containing natural or non-natural sialic acid. Bioorganic & medicinal chemistry. 2013;21(16):4778–85.

23. Yamakawa N, Vanbeselaere J, Chang LY, Yu SY, Ducrocq L, Harduin-Lepers A, et al. Systems glycomics of adult zebrafish identifies organ-specific sialylation and glycosylation patterns. Nat Commun. 2018;9(1):4647.

24. Moremen KW, Ramiah A, Stuart M, Steel J, Meng L, Forouhar F, et al. Expression system for structural and functional studies of human glycosylation enzymes. Nat Chem Biol. 2018;14(2):156–62.

25. Skretas G, Carroll S, DeFrees S, Schwartz MF, Johnson KF, Georgiou G. Expression of active human sialyltransferase ST6GalNAcI in Escherichia coli. Microbial Cell Factories. 2009;8(1):11.

26. Bauer MC, Xue WF, Linse S. Protein GB1 folding and assembly from structural elements. Int J Mol Sci. 2009;10(4):1552–66.

27. Huth JR, Bewley CA, Clore GM, Gronenborn AM, Jackson BM, Hinnebusch AG. Design of an expression system for detecting folded protein domains and mapping macromolecular interactions by NMR. Protein Science. 1997;6(11):2359–64.

28. Song S-J, Diao H-P, Moon B, Yun A, Hwang I. The B1 Domain of Streptococcal Protein G Serves as a Multi-Functional Tag for Recombinant Protein Production in Plants. Frontiers in Plant Science. 2022;Volume 13 – 2022.

29. Mohl JE, Gerken TA, Leung M-Y. ISOGlyP: de novo prediction of isoform-specific mucin-type O-glycosylation. Glycobiology. 2020.

30. Wardman JF, Sim L, Liu J, Howard TA, Geissner A, Danby PM, et al. A high-throughput screening platform for enzymes active on mucin-type O-glycoproteins. Nat Chem Biol. 2023;19(10):1246–55.

31. Miller A, Schröder KL, Braun KE, Steindorf C, Ottermanns R, Roß-Nickoll M, et al. Temperature-dependence of early development of zebrafish and the consequences for laboratory use and animal welfare. PLoS One. 2025;20(12):e0340193.

32. Lancel L, Dangudubiyyam S, Simon C, Segura H, Biot C, Guérardel Y, et al. An integrated workflow for real-time chemoenzymatic CMP-sialic acid preparation and a bioorthogonal microplate sialyltransferase assay (MPSA). Biol Methods Protoc. 2026;11(1):bpag058.

33. Sim L, Thompson N, Geissner A, Withers SG, Wakarchuk WW. Mammalian sialyltransferases allow efficient Escherichia coli-based production of mucin-type O-glycoproteins but can also transfer Kdo. Glycobiology. 2022;32(5):429–40.

34. Lindhout T, Iqbal U, Willis LM, Reid AN, Li J, Liu X, et al. Site-specific enzymatic polysialylation of therapeutic proteins using bacterial enzymes. Proc Natl Acad Sci U S A. 2011;108(18):7397–402.

35. Du T, Buenbrazo N, Kell L, Rahmani S, Sim L, Withers SG, et al. A Bacterial Expression Platform for Production of Therapeutic Proteins Containing Human-like O-Linked Glycans. Cell Chem Biol. 2019;26(2):203–12.e5.

36. Cheng Y, Patel DJ. An efficient system for small protein expression and refolding. Biochemical and Biophysical Research Communications. 2004;317(2):401–5.

37. Thompson NK, LeClaire LTN, Rodriguez Perez S, Wakarchuk WW. Investigation of sequon engineering for improved O-glycosylation by the human polypeptide N-acetylgalactosaminyl transferase T2 isozyme and two orthologues. Biochem J. 2021;478(19):3527–37.

38. Pluvinage B, Ficko-Blean E, Noach I, Stuart C, Thompson N, McClure H, et al. Architecturally complex O-glycopeptidases are customized for mucin recognition and hydrolysis. Proc Natl Acad Sci U S A. 2021;118(10).

39. Medley BJ, Leclaire L, Thompson N, Mahoney KE, Pluvinage B, Parson MAH, et al. A previously uncharacterized O-glycopeptidase from Akkermansia muciniphila requires the Tn-antigen for cleavage of the peptide bond. J Biol Chem. 2022;298(10):102439.

40. Janesch B, Baumann L, Mark A, Thompson N, Rahmani S, Sim L, et al. Directed evolution of bacterial polysialyltransferases. Glycobiology. 2019;29(7):588–98.

